# Two pathways link lip movements to lexical semantic representations: envelope tracking and viseme-based prediction refinement

**DOI:** 10.64898/2026.11.29.769986

**Authors:** Jiawang Yang, Lei Zhang, Guowei Wu, Yi Du

## Abstract

Seeing a talker’s mouth strengthens neural tracking of the speech envelope and enhances the representation of articulatory features. How these sensory and phonetic benefits extend to the representation of word meaning in context, however, has not been established. We tested two pathways linking lip movements to lexical representations during continuous speech. One draws on the timing of mouth movements to track the target voice. The other draws on the shape of the mouth at speech onset to refine predictions about upcoming words. We analyzed magnetoencephalography from 29 listeners who heard Mandarin stories with or without a view of the target talker’s mouth, alone or with a competing voice. Both pathways were tested against a common measure of lexical-semantic representation, the decodability of contextual word embeddings. In the envelope-tracking pathway, early decoding of the target speech envelope linked lip-contour decoding to word-embedding decoding in both audiovisual conditions. To test the prediction-refinement pathway, we developed viseme-based surprisal reduction (VBSR), which quantifies the gain in the target character’s log probability when contextual predictions are weighted by compatibility with its initial articulation. In single-speaker audiovisual speech, VBSR decoding linked articulatory-feature decoding to word-embedding decoding, even when the articulatory decoder used first phonemes alone. Seeing the talker also advanced the latency of VBSR decoding by 39.5 ms in single-speaker speech. Together, these findings support a dual-pathway account in which tracking the target voice and narrowing contextually predicted candidates both link visible articulation to lexical representations.

## Introduction

Watching a talker’s mouth helps listeners recognize speech in noise (1, 2) and can facilitate comprehension and speed word processing even when speech is clearly audible (3, 4). To understand how these benefits arise, we need to connect what listeners see to how they represent a word in its unfolding context. Lip movements provide two kinds of evidence: their timing follows the rhythm of the voice, and their configuration constrains which speech sounds the talker could be producing. Do these cues reach lexical representations through two pathways, one involving tracking of the target voice and the other involving refinement of predictions about upcoming words?

The proposed envelope-tracking pathway begins with the temporal correspondence between the mouth and the voice. Seeing the talker strengthens neural tracking of the speech envelope, particularly when background noise disrupts that tracking (5, 6), and cortical activity also tracks the talker’s mouth movements (5). These findings establish a link between visible articulation and the neural representation of speech acoustics. The missing link is to the lexical representation of the same passage. If tracking the envelope helps listeners recover words in context, then early envelope decoding should account for an association between decoding of the lip contour and decoding of contextual word embeddings.

The proposed prediction-refinement pathway begins with the lexical candidates suggested by the preceding discourse. During narrative listening, neural activity tracks both contextual embeddings and the probabilities of upcoming words (7, 8). Expectations about words also constrain predictions about their constituent sounds (8). Seeing a talker can alter neural responses to a word’s fit with its sentence context (9) and strengthen EEG tracking of text-derived surprisal in monolingual listeners (10). In a study that modeled mouth informativeness alongside prosody and gestures, its interaction with surprisal was uncertain (11). Text-derived surprisal quantifies how unexpected a word is given the preceding text. To trace a pathway from visible articulation to lexical representations, we also need to quantify how much the onset viseme changes that expectation.

We developed viseme-based surprisal reduction (VBSR) to quantify what a visible onset adds to predictions from context. An onset viseme groups initial speech sounds with similar visible articulations. For each Mandarin character, we estimated the probabilities of candidate continuations from the preceding text and reweighted them by how compatible each candidate’s initial phoneme was with the target’s viseme. VBSR is the decrease in the target character’s surprisal after this update.

Visible articulations help listeners distinguish similar-sounding words (12, 13), constrain the candidate set in models of isolated-word recognition (14), and can activate lexical candidates from the first visible gesture (15). The visual salience of the initial phoneme interacts with sentence context in early auditory responses (16) and modulates the later N400 effect of semantic constraint (17). A competing voice lets us examine both pathways under different listening demands. Visible speech helps listeners follow the target voice (18, 19), and context can aid comprehension in noise (20). We estimated contextual probabilities with GPT-2 (21) and derived the compatibility weights from Mandarin viseme similarities (22).

To examine how these two pathways operate under different listening demands, we recorded magnetoencephalography (MEG) while participants listened to continuous Mandarin stories. We varied whether listeners could see the target talker’s mouth and whether they heard a competing voice. Seeing the mouth strengthened neural tracking of the attended speech envelope, and early envelope decoding linked lip-contour and contextual word-embedding decoding in both audiovisual conditions. In single-speaker speech, visible lip movements shortened VBSR decoding latency. In audiovisual trials in that setting, VBSR decoding also partly accounted for the association between articulatory-feature and word-embedding decoding, even when articulatory decoding used first phonemes alone. Our findings suggest that lip movements support lexical representations through speech tracking across listening environments, with the clearest evidence for prediction refinement in single-speaker speech.

## Results

### Seeing the talker improved self-rated comprehension under competition

We analyzed comprehension-question accuracy and self-rated comprehension for all 30 participants using separate 2 × 2 repeated-measures ANOVAs. The factors were modality (audiovisual vs. audio-only) and listening environment (single vs. dual speaker). For question accuracy, the tests were inconclusive for modality (*F*(1, 29) = 1.88, *P* = 0.181, *η*_p_^2^ = 0.06), listening environment (*F*(1, 29) = 1.00, *P* = 0.326, *η*_p_^2^ = 0.03), and their interaction (*F*(1, 29) = 0.02, *P* = 0.879, *η*_p_^2^ = 0.00).

Participants reported better comprehension in audiovisual than audio-only trials (*F*(1, 29) = 14.93, *P* < 0.001, *η*_p_^2^ = 0.34) and in single- than dual-speaker trials (*F*(1, 29) = 26.16, *P* < 0.001, *η*_p_^2^ = 0.47). The interaction was significant (*F*(1, 29) = 4.31, *P* = 0.047, *η*_p_^2^ = 0.13). Follow-up comparisons showed a visual benefit in dual-speaker trials (*t*(29) = 4.03, *P* < 0.001, Cohen’s *d* = 0.72). The corresponding comparison in single-speaker trials was inconclusive (Cohen’s *d* = 0.21). Participants reported poorer comprehension with a competing talker in both audio-only trials (*t*(29) = 4.65, *P* < 0.001, Cohen’s *d* = 0.99) and audiovisual trials (*t*(29) = 3.02, *P* = 0.005, Cohen’s *d* = 0.49). The drop in perceived comprehension was smaller when the talker’s mouth was visible.

### Seeing the talker strengthened decoding of the attended speech envelope

To test which speech features could be recovered from MEG activity and how their decoding varied across conditions, we analyzed sensor-level recordings from 29 participants listening to continuous Mandarin stories. We fit ridge regression decoders at each time lag and evaluated predictions for five speech features on held-out stories (**Fig. 1**). Participants heard the target talker alone (SS) or with a competing talker (DS), with a view of the target talker’s mouth (AV) or with audio only (AO). Decoding of the attended speech envelope yielded above-zero clusters spanning the plotted lag range in all four conditions (**Fig. 2A**). Peaks fell between 167 and 200 ms, reaching 0.119 in AV/SS, 0.110 in AO/SS, 0.060 in AV/DS, and 0.046 in AO/DS.

**Fig. 1.**
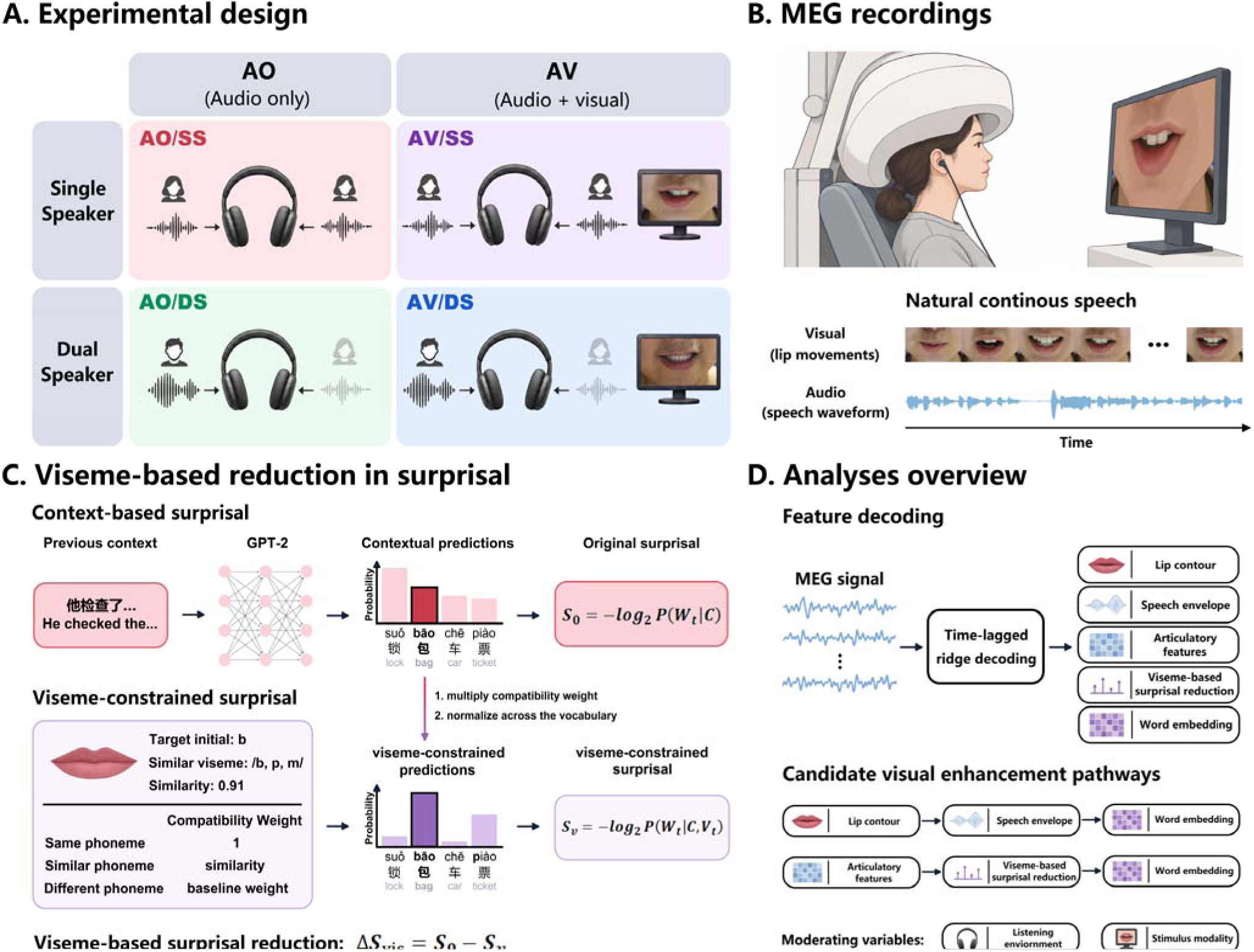
Experimental design and analysis of continuous audiovisual speech. (**A**) In the single-speaker conditions, participants heard the target talker alone. In the dual-speaker conditions, the target and competing voices were mixed and presented without spatial separation. Participants saw the target talker’s mouth in AV and a fixation cross in AO. (**B**) MEG was recorded during continuous Mandarin speech. Frames and the waveform illustrate the visual and auditory streams. (**C**) The contextual probabilities from GPT-2 were multiplied by the onset compatibility weights and rescaled to sum to one. Viseme-based surprisal reduction (VBSR) was the difference in surprisal for the target character before and after reweighting. (**D**) Ridge decoders estimated the time courses of five speech features from MEG. The two diagrams below show the indirect associations tested with moderated mediation. AO, audio only. AV, audiovisual. SS, single speaker. DS, dual speaker.

**Fig. 2.**
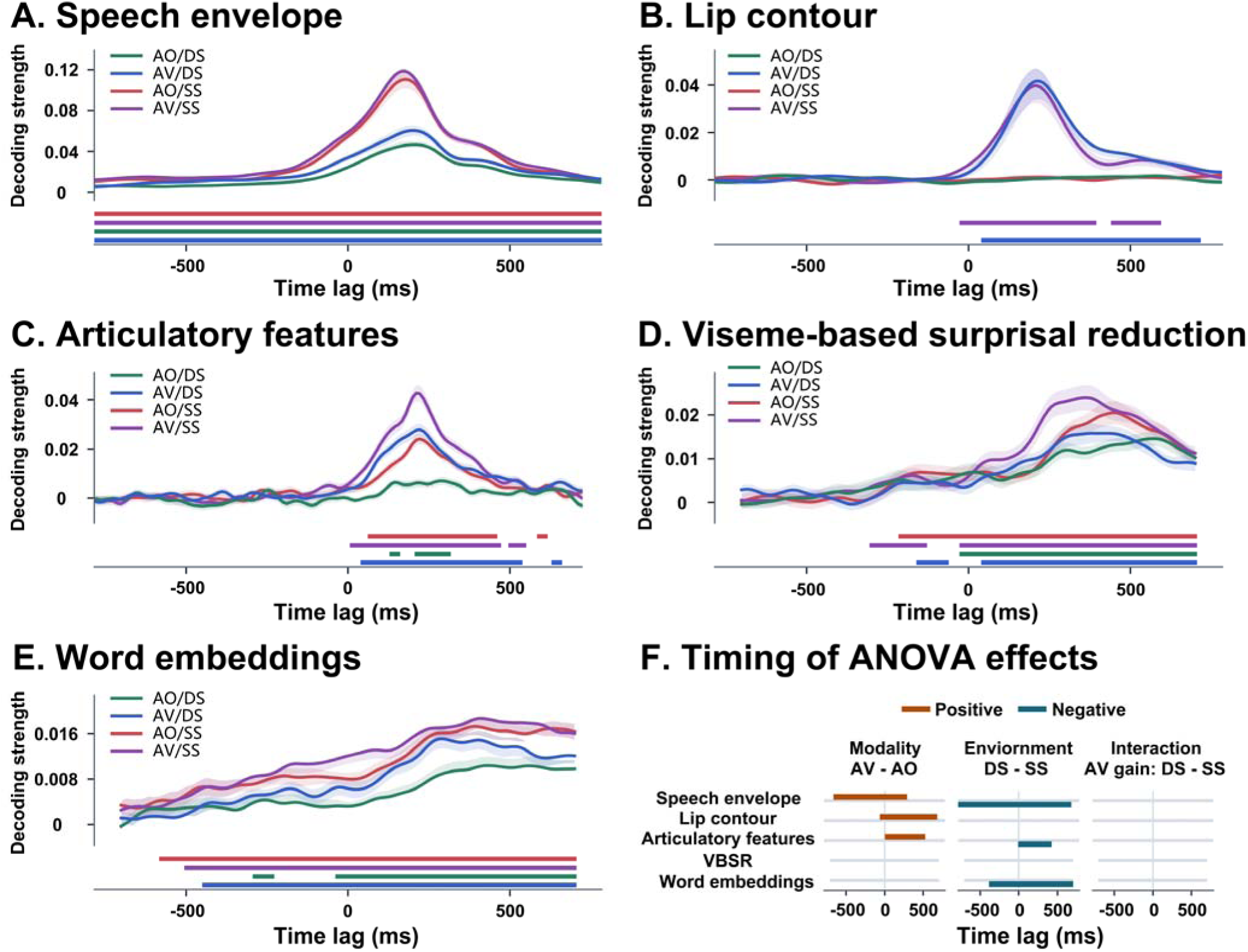
Time courses of feature decoding by modality and listening environment. (**A–E**) Decoding of the attended speech envelope, lip contour, articulatory features, VBSR, and contextual word embeddings. Curves show the means across 29 participants, and shading indicates ±1 SEM. Colored bars mark clusters of above-zero decoding in the sign-flip permutation tests. (**F**) Clusters for the factorial contrasts that survived sign-flip cluster correction. The modality contrast is AV minus AO, the environment contrast is DS minus SS, and their interaction is the difference in AV–AO between DS and SS. Orange marks positive contrasts and teal marks negative contrasts. Positive lags place the MEG response after the stimulus event. AO, audio only. AV, audiovisual. SS, single speaker. DS, dual speaker.

Lip-contour decoding yielded above-zero clusters in the AV conditions, with peaks at 211 ms (0.040 in AV/SS and 0.042 in AV/DS, **Fig. 2B**). Articulatory features were decodable in all four conditions, with the highest mean correlation in AV/SS (*r* = 0.043 at 211 ms, **Fig. 2C**). VBSR and word embeddings were also decodable in every condition. In AV/SS, their decoding peaks fell at later lags (VBSR, 0.024 at 356 ms, and word embeddings, 0.019 at 411 ms, **Fig. 2D and E**).

The factorial analysis showed that seeing the talker strengthened speech-envelope decoding (AV > AO, −656 to 289 ms, cluster-corrected *P* = 0.002) and that competition weakened it (SS > DS, −778 to 678 ms, cluster-corrected *P* < 0.001, **Fig. 2F**). The modality effect also favored AV for lip contour (−56 to 678 ms) and articulatory features (11 to 522 ms), with both cluster-corrected *P* < 0.001. Listening environment also affected decoding of articulatory features (0 to 422 ms, cluster-corrected *P* = 0.005) and word embeddings (−378 to 700 ms, cluster-corrected *P* = 0.001), with stronger decoding in SS. The exploratory speech-envelope contrast suggested a larger AV–AO benefit in DS from 200 to 356 ms (uncorrected *P* ≤ 0.05). This interaction fell short of significance after cluster correction (**Fig. 2F**).

### Seeing the talker advanced the latency of VBSR decoding in single-speaker speech

VBSR was decodable in all four conditions (Fig. 2D). No contrast in decoding strength survived cluster correction (Fig. 2F). We assessed timing using the lag at which the decoding curve reached half its positive area between 0 and 600 ms. In SS, this latency was 39.5 ms earlier in AV than in AO (347.9 ± 10.3 vs. 387.4 ± 8.6 ms, mean ± SEM, n = 29, two-sided paired permutation test, Holm-adjusted P = 0.009, Fig. 3B). In DS, the estimated advance was 15.9 ms (356.7 ± 12.6 vs. 372.6 ± 18.5 ms, Holm-adjusted P = 0.299, Fig. 3A). These tests quantify the visual effect within each environment. Whether competition changed the magnitude of that effect remains unresolved.

**Fig. 3.** VBSR decoding latency in dual- and single-speaker speech. **(A)** Dual speaker. **(B)** Single speaker. Left, mean decoding curves for 29 participants with ±1 SEM shading. Gray shading marks the window used to estimate decoding latency. Colored dashed lines mark mean latencies. Colored bands and horizontal bars show ±1 SEM. Right, violins show the participant-level latency estimates reconstructed by jackknifing. Gray lines connect estimates for the same participant. Large outlined circles and error bars show group means ±1 SEM. Brackets indicate two-sided paired permutation tests with Holm correction across the two environments. **, adjusted *P* < 0.01. n.s., adjusted *P* ≥ 0.05. AO, audio only. AV, audiovisual. SS, single speaker. DS, dual speaker.

### Early speech-envelope decoding linked visible speech to lexical decoding

We tested whether decoding of the attended speech envelope accounted for an association between lip-contour and contextual embedding decoding across chunks (Fig. 4A). Pointwise 95% confidence intervals (CIs) for the indirect effect lay above zero from 89 to 222 ms in AV/DS (peak indirect β = 0.017, 95% CI [0.001, 0.038]) and from 89 to 178 ms in AV/SS (peak indirect β = 0.014, 95% CI [0.006, 0.021], Fig. 4D). The intervals included zero at every plotted lag in both AO conditions. The AV intervals describe where the associations occurred on the observed curves. Inferences at individual lags are unadjusted for multiple comparisons.

**Fig. 4.**
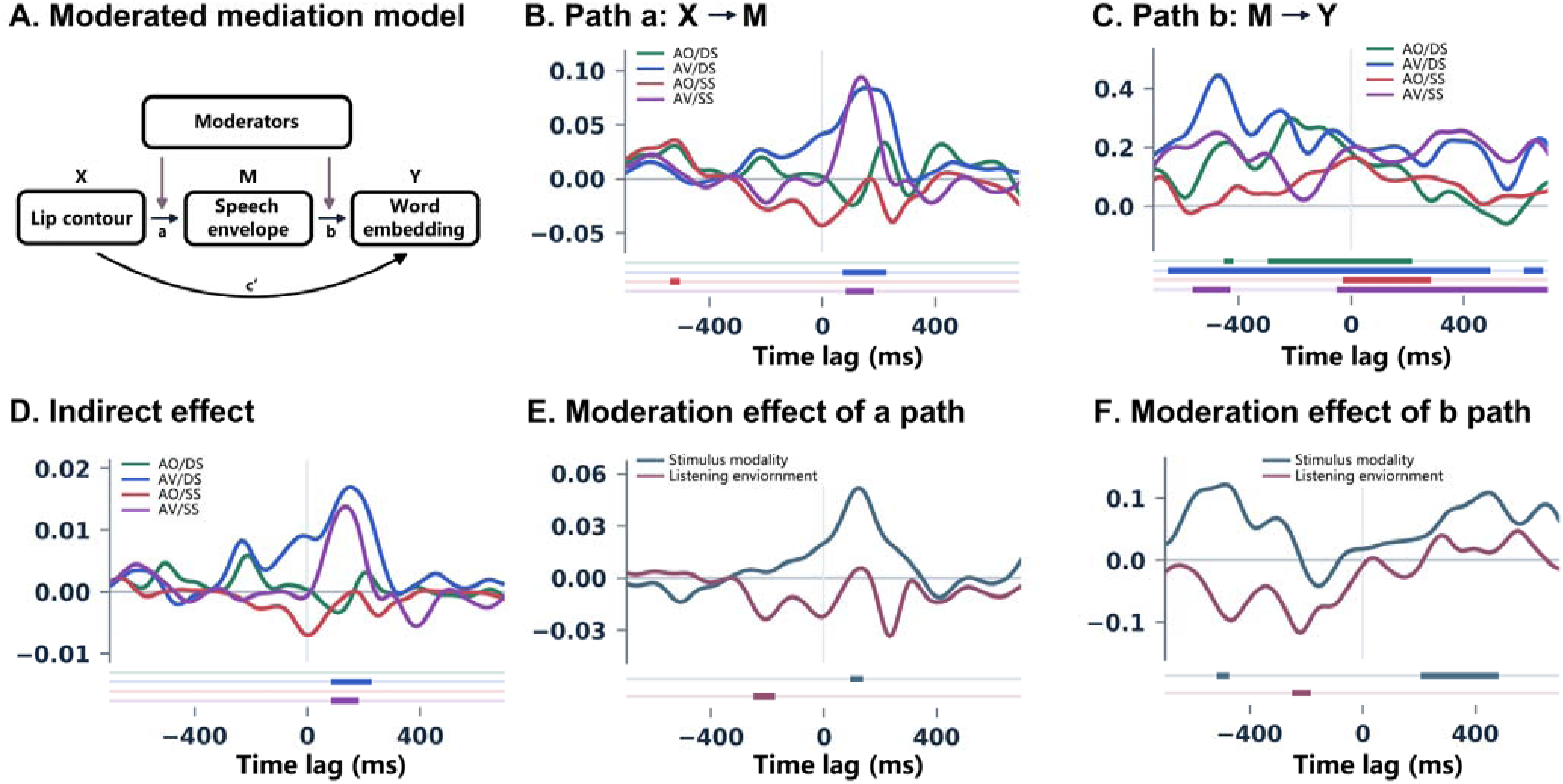
Time-resolved moderated mediation through speech-envelope decoding. **(A)** Lip-contour decoding (X) was the predictor, speech-envelope decoding (M) the mediator, and contextual word-embedding decoding (Y) the outcome. The model was fit to chunk-level scores separately at each envelope lag. **(B and C)** Conditional estimates of path a (X to M) and path b (M to Y, adjusted for X), respectively. **(D)** Conditional indirect effects (a × b). **(E and F)** Moderation of paths a and b, respectively, by modality and listening environment. Dark segments mark lags at which the pointwise 95% confidence intervals from participant resampling excluded zero. These intervals were unadjusted across lags. AO, audio only. AV, audiovisual. SS, single speaker. DS, dual speaker.

The lip-to-envelope association (path a) was detectable at early positive lags in AV speech. The envelope-to-embedding association (path b) was detectable over broader intervals spanning zero (**Fig. 4B and C**). At positive lags, the modality contrast favored AV from 100 to 133 ms on path a and from 211 to 478 ms on path b (**Fig. 4E and F**).

### VBSR linked articulatory and lexical decoding in audiovisual single-speaker speech

In the second mediation model, we asked whether VBSR decoding accounted for part of the association between articulatory-feature and word-embedding decoding (**Fig. 5A**). The model used a single decoding score per feature and speech chunk. We averaged articulatory-feature and VBSR decoding strength in 50-ms windows centered on their respective group peaks for each condition. The word-embedding outcome used the same 400–600 ms window as in the envelope model. The indirect effect through VBSR was positive in AV/SS (indirect *β* = 0.015, 95% CI = [1.38 × 10⁻⁴, 0.036], **Fig. 5D**). In this condition, articulatory-feature decoding was positively associated with VBSR decoding (path a, *β* = 0.126, 95% CI = [0.017, 0.250]). VBSR decoding was positively associated with word-embedding decoding after adjustment for articulatory-feature decoding (path b, *β* = 0.119, 95% CI = [0.019, 0.215], **Fig. 5B and C**). The CIs for both paths and the indirect effect included zero in the other three conditions. The moderation CIs for modality and listening environment included zero on both paths (**Fig. 5E and F**).

**Fig. 5.** Moderated mediation through viseme-based surprisal reduction. (**A**) Articulatory-feature decoding (X) was the predictor, VBSR decoding (M) the mediator, and contextual word-embedding decoding (Y) the outcome. (**B and C**) Conditional estimates of path a (X to M) and path b (M to Y, adjusted for X), respectively. (D) Conditional indirect effects (a × b). (**E and F**) Moderation of paths a and b, respectively, by modality and listening environment. Diamonds mark estimates and horizontal lines show 95% confidence intervals from participant resampling. Filled diamonds mark intervals that exclude zero. AO, audio only. AV, audiovisual. SS, single speaker. DS, dual speaker.

### The VBSR association was detectable using first-phoneme information

We refitted the VBSR model separately using articulatory decoding from first phonemes or phonemes in position two or later (**Fig. 6**). In AV/SS, the indirect effect was positive in the first-phoneme model (indirect *β* = 0.013, 95% CI = [0.001, 0.029]). The CI included zero in the later-phoneme model (indirect *β* = 0.003, 95% CI = [−0.013, 0.021]). In both models, the CIs for the indirect effects in the other three conditions and for both indices of moderated mediation included zero. The first-phoneme result is consistent with the use of onset information in updating word predictions. A direct comparison of the indirect effects would be needed to determine whether they differ by phoneme position.

**Fig. 6.**
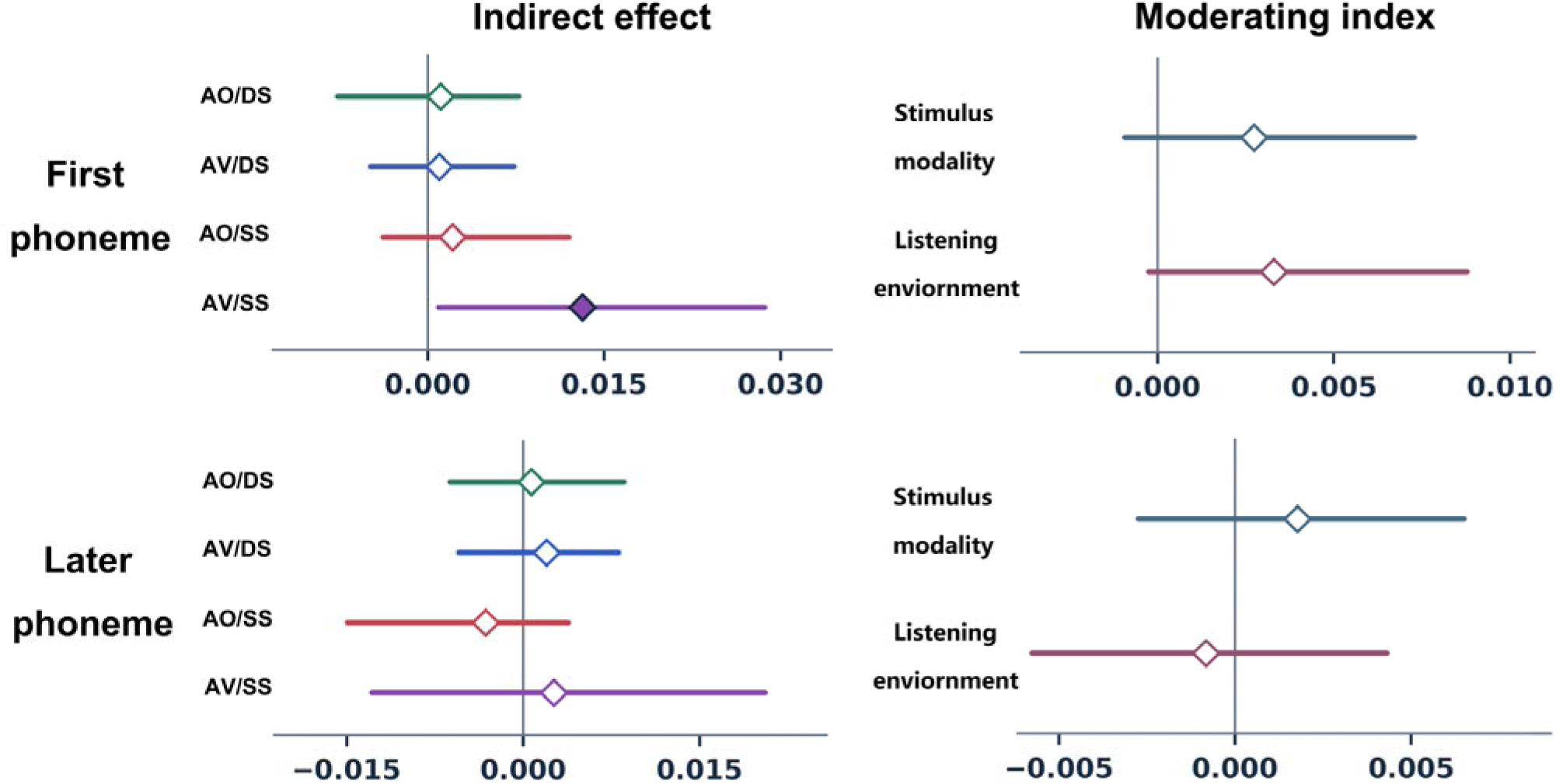
Indirect effects through VBSR for first and later phonemes. Articulatory-feature decoding was estimated separately for first phonemes (top) and for phonemes in positions two and later (bottom). Both models used the same VBSR and word-embedding decoding scores. Left, conditional indirect effects. Right, indices of moderated mediation for modality (AV vs. AO) and listening environment (SS vs. DS). Each index was averaged over the levels of the other factor. Diamonds mark estimates and horizontal lines show 95% confidence intervals from participant resampling. Filled diamonds mark intervals that exclude zero. AO, audio only. AV, audiovisual. SS, single speaker. DS, dual speaker.

## Discussion

How does seeing the mouth of a talker contribute to the representation of words in context? Two sets of associations converged on the same lexical measure. In both audiovisual conditions, early decoding of the attended speech envelope linked decoding of lip movements to decoding of contextual word embeddings. In single-speaker audiovisual speech, decoding of VBSR linked the representation of articulatory features to those same embeddings. This association was detectable using first phonemes alone, and the VBSR time course shifted earlier when the mouth was visible. The common lexical outcome connects two findings often studied separately: visual timing helps listeners track the target voice, and visible articulation provides evidence about which word fits the unfolding discourse.

Visible articulation enhances neural tracking of the speech envelope (5, 6, 23). Our results connect this established sensory effect to variation in lexical decoding within a passage. In both audiovisual conditions, lip-contour decoding covaried with envelope decoding at early positive lags, and envelope decoding was associated with later embedding scores after adjustment for lip-contour decoding. This pattern is compatible with the idea that following the target rhythm helps listeners recover lexical information. Shared variation in attention, passage difficulty, or the quality of the neural signal could also contribute to correlations among decoding scores.

VBSR expresses how informative the target onset is given the preceding text. A lip closure, for example, provides little new evidence if the context already favors continuations beginning with a compatible viseme. The same closure can substantially increase the probability of a compatible target when most predicted continuations begin differently. The score uses the annotated initial phoneme as a proxy for the viseme. For each occurrence of a character in a passage, we used the same stimulus-derived VBSR value in the audio-only and audiovisual conditions. The earlier latency in single-speaker audiovisual speech indicates that the distribution of decoding strength over time shifted earlier. Because this statistic depends on the shape of the curve, the 39.5-ms shift cannot specify the onset time of a listener’s prediction update.

Competition offers a way to distinguish accounts of how listeners use visible speech. Previous work links visual cues to target selection and the use of predictive cues in noise (24, 25). Here, seeing the mouth reduced the perceived difficulty of following a competing voice, although comprehension-question accuracy showed no reliable visual benefit. The indirect association through the speech envelope was detectable in both audiovisual conditions. The exploratory analysis suggested a larger visual gain in envelope decoding under competition at some lags. The interaction did not survive cluster correction. In single-speaker audiovisual speech, the indirect association through VBSR was detectable with the full set of articulatory features and with first phonemes alone. The estimates leave open whether competition changed the relative contributions of these cues. One possibility is that listeners rely more on visible lip movements to keep track of the target voice under competition. Comparing the indirect effects between the two audiovisual conditions would test whether either association changes under competition.

In Haider et al.’s forward encoding analysis of multi-speaker speech, adding phoneme and word-onset regressors to the spectrogram model yielded no significant additional visual benefit (19). Their backward reconstruction analysis showed a visual benefit for word onsets in unmasked dual-speaker speech. A word-onset regressor marks when a word begins. VBSR varies across onsets according to how much the onset cue changes the model’s contextual probability of the target. These measures address different aspects of lexical processing. Comparing them alongside text-only surprisal and phoneme-based predictors would clarify how much of the timing effect is specific to the model’s viseme grouping.

Several features of the design constrain the mechanistic interpretation. Mediation among decoding scores estimates conditional associations (26). The decoding windows overlap in time, and the envelope analyses use pointwise confidence intervals across lags. The estimates therefore leave the direction of information transfer and its precise timing open. Likewise, a positive indirect effect in the first-phoneme model does not establish a difference from later phonemes. Claims about differences across positions or listening environments require a direct contrast (27). Finally, contextual embeddings capture multiple properties of characters in discourse. Their decodability provides an operational measure of lexical processing whose semantic specificity remains to be tested.

In conclusion, the dual-pathway account brings two properties of lip movements into the same explanation of lexical processing. The timing of mouth movements follows the target voice, and the configuration of the mouth constrains which predicted continuations are plausible. By relating envelope tracking and viseme-based prediction refinement to the same contextual word embeddings, the present findings trace both associations to the level at which words are represented in a continuous narrative.

## Materials and Methods

### Participants

Thirty right-handed native speakers of Mandarin participated. All had normal pure-tone hearing in both ears (thresholds <25 dB HL at frequencies from 250 to 8,000 Hz) and no history of brain injury or psychiatric illness. The behavioral sample included all 30 participants. We excluded one participant because of poor MEG data quality, leaving 29 participants in the MEG analyses. The MEG sample comprised 18 female and 11 male participants aged 18–27 years (mean = 21.93 years, SD = 2.78).

### Stimuli and experimental procedure

We used six 60-s excerpts from a Chinese translation of Jules Verne’s *Twenty Thousand Leagues under the Sea*, taken from the audiovisual recordings of Fu et al. (28). A male talker and a female talker each read three excerpts in a sound-attenuated room. The recordings used a Canon EOS 600D camera and an NT1-A1 microphone. Each video showed only the talker’s mouth region, centered in the frame. Videos were recorded at 1,280 × 720 pixels and 30 frames/s, and audio was sampled at 48 kHz. We matched the excerpts in root-mean-square amplitude and set the playback level to 65 dB.

Each participant completed the four conditions analyzed here (**Fig. 1A and B**). In the single-speaker (SS) conditions, participants heard the target talker alone. In the dual-speaker (DS) conditions, the male and female voices were mixed at equal levels (0 dB target-to-masker ratio) and presented without spatial separation. In audiovisual (AV) trials, participants saw the target talker’s mouth movements in sync with the speech. In audio-only (AO) trials, they saw a central fixation cross.

Each excerpt served as the target once in each condition, giving six trials per condition. We counterbalanced trial order across participants using a Latin square and presented the target excerpts in pseudorandom order within blocks. A text cue at the start of each trial indicated whether to attend to the male or female voice. In AV trials, the first video frame stayed on screen for 3 s before synchronized playback began. Participants listened to the cued voice while looking at the mouth in AV trials or at the cross in AO trials. After each excerpt, they answered a comprehension question with four response options and rated how well they had understood the target passage, from 1 (understood completely) to 5 (did not understand at all).

### MEG and structural MRI acquisition

We recorded MEG at 1,200 Hz using a 275-channel CTF system while participants sat upright in a magnetically shielded room. Three coils placed at the nasion and the left and right preauricular points tracked head position.

We acquired T1-weighted structural images on a 3-T Siemens Magnetom Trio scanner with participants lying supine. Scans covered the skull base to the vertex. The magnetization-prepared rapid acquisition gradient echo (MPRAGE) sequence used a repetition time of 2,200 ms and an echo time of 3.49 ms. It acquired 192 slices with a 256-mm field of view and 1-mm isotropic voxels.

### MEG preprocessing

We preprocessed the MEG recordings in MATLAB using FieldTrip (29). We segmented the recordings using stimulus triggers and corrected each segment relative to the 3 s before speech onset. We band-pass filtered the data at 0.1–40 Hz and resampled them to 90 Hz. We estimated 40 independent components with Infomax on a parallel copy band-pass filtered at 1–40 Hz and resampled to 90 Hz. We identified components associated with blinks, eye movements, or cardiac activity by inspecting their time courses and topographies. We applied the decomposition to the 0.1–40 Hz data to remove those components. The decoding analyses used 273 sensors and 5,400 samples per 60-s excerpt.

### Stimulus representations

We passed each speech waveform through 16 gammatone filters with logarithmically spaced center frequencies from 100 to 4,000 Hz. In each band, the magnitude of the Hilbert analytic signal defined the amplitude envelope. We averaged the 16 envelopes, resampled the broadband envelope to 90 Hz, and aligned it to the MEG time base.

We measured lip motion as the area enclosed by the lip contour in each sampled video frame, using MATLAB code adapted from Park et al. (5). We extracted contours for the female talker at 30 frames/s. For the male talker, we downsampled the video to 15 frames/s and manually identified the lip region in each retained frame before extracting its contour and computing its area. We resampled both area time series to 90 Hz. In Praat, we manually aligned the speech envelope and lip contour and marked each Chinese character’s onset on the common stimulus timeline. For decoding the two continuous features, we placed reference events every five samples. Each event was assigned the mean of the nine samples centered on it.

We reduced 29 articulatory features to eight components by principal component analysis (PCA) and used the scores at phoneme onsets. The features covered manner of articulation, tongue position, lip configuration, nasality, and tenseness. We aligned word embeddings from the last hidden layer before the output layer to lexical onsets and retained 10 PCA components from a single fit across the six stories.

### Viseme-based surprisal reduction

For each target character, we used the preceding text of the story as input to a Mandarin GPT-2 model (21). The model assigned a context-based probability to each candidate continuation. We used Pinyin conversion to identify the initial phoneme of the target character and of each candidate. We gave candidates with the same initial phoneme as the target a weight of 1. For a different phoneme in the same Mandarin viseme group, we used the published within-group similarity (22). For a phoneme outside the group or one we could not identify, the weight was the reciprocal of the number of spoken phonemes outside the group in the 40-phoneme inventory.

We set probabilities for special model entries, including the unknown-entry marker, to zero and rescaled the remaining probabilities to sum to one. We multiplied each candidate’s probability by its compatibility weight. Dividing by the sum of all the weighted values restored a total probability of one. For a candidate *w*, the viseme-constrained probability was

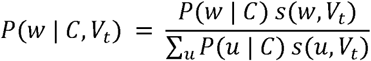

Here, *C* is the preceding context, *V_t_* is the viseme cue specified by the actual initial phoneme of target *W_t_*, and *s*(*w,V_t_*) is the compatibility weight for candidate *w*. The index u in the denominator runs over the model vocabulary. VBSR is context-only surprisal minus viseme-constrained surprisal, in bits (**Fig. 1C**).

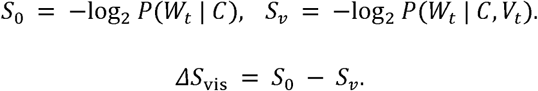

For an identified target onset with compatibility weight 1, VBSR equals the negative base-2 logarithm of the context-weighted mean compatibility across candidates. A larger value therefore indicates that the observed onset was less compatible with the model’s prior distribution. After removing punctuation, we placed each value at the sample closest to the target onset on the 90-Hz grid and coded missing values as zero. The same stimulus-derived VBSR was used in the AO and AV conditions.

### Time-resolved feature decoding

For each participant, condition, and feature, we fit a separate ridge decoder at each response lag. Positive lags place the MEG response after the stimulus event. We standardized each MEG channel within each story before extracting events. For events with enough data to sample a ±800-ms interval, we averaged each sensor’s signal in a window centered on the lag of interest. The character-aligned features (VBSR and word embeddings) used a nominal 200-ms window, on the order of the duration of a spoken Mandarin character. The articulatory features, speech envelope, and lip contour used a nominal 50-ms window to reflect briefer phonetic events or the 56-ms spacing between reference events. Lag centers ranged from −778 to +778 ms for the shorter window and −700 to +700 ms for the longer window, in 11.11-ms steps.

In each outer fold, we held out one entire story. Within the five training stories, we used leave-one-story-out validation to select a ridge penalty for each target dimension from 30 logarithmically spaced values between 1 and 10¹⁵. The penalty that gave the highest mean validation Pearson correlation across folds and lags was used at every lag for that dimension. Target scales were estimated from training events and applied to the held-out data. For scoring, we divided each held-out story into two contiguous, nonoverlapping chunks with balanced numbers of retained character onsets. Chunk boundaries were shared across features. The decoder was trained on complete stories and scored separately in the two test chunks.

We decoded the eight articulatory dimensions separately and calculated the Pearson correlation between predicted and observed values for each dimension in held-out data. We averaged the correlations, giving equal weight to each dimension. This score retained information that articulation shares with speech acoustics and the visible movements of the talker’s mouth.

For the other features, we used back-to-back regression (30) to estimate how well each feature was decoded after accounting for related stimulus features. In each held-out chunk, at each lag, we used ordinary least squares to regress the first-stage predictions on the centered observed targets and controls. The score for each dimension was the coefficient of its matched target. Because mouth area and speech amplitude covary (31), we controlled for the speech envelope when scoring the lip contour and for the lip contour when scoring the envelope. When scoring VBSR and word embeddings, we included both traces to test whether lexical information was recoverable after accounting for acoustic amplitude and visible lip motion. The embedding model included all 10 embedding dimensions, and we averaged their matched coefficients. For the group decoding and latency analyses, we averaged the two chunks within each of the six stories and then averaged across stories for each participant, condition, feature, and lag.

### Group contrast on decoding strength

We summarize decoding curves as means ± SEM across participants. For each feature and condition, we tested whether held-out scores were greater than zero at each lag using a one-sided one-sample *t* statistic. We combined adjacent lags with pointwise *P* < 0.05 and summed their *t* statistics to obtain the cluster mass. In each of 10,000 permutations, the same random sign for a given participant was applied across all lags and curves. The maximum positive cluster mass within each feature–condition curve gave the null distribution for that curve. This controlled the familywise error rate across lags within the curve at α = 0.05. We calculated permutation *P* values as the exceedance count plus one, divided by the number of permutations plus one.

At each lag, a two-factor repeated-measures ANOVA tested the modality contrast (AV minus AO), the environment contrast (DS minus SS), and their interaction (AV–AO in DS minus AV–AO in SS). Each one-degree-of-freedom *F* statistic was the square of the corresponding across-participant paired-contrast *t* statistic. We examined pointwise contrasts at uncorrected *P* ≤ 0.05 as an exploratory analysis. For cluster correction (32), we grouped adjacent lags with the same contrast sign and pointwise *P* < 0.05. Cluster mass was the sum of the *F* statistics. Across 10,000 sign-flip draws, the same random sign for each participant was applied to all contrasts, features, and lags. We compared each observed cluster mass with the distribution of the maximum per draw across all features, contrasts, lags, and both signs to control familywise error at α = 0.05.

### Group contrast on VBSR decoding latency

We defined VBSR decoding latency (FA50) as the lag at which half the positive area under the curve from 0 to 600 ms had accumulated (33). In each condition, we formed 29 leave-one-participant-out group curves. For each curve, we set negative scores to zero, integrated the remaining area by the trapezoid rule, and interpolated linearly to find the 50% point. The estimate depends on the shape of the decoding curve within the analysis window. For each participant, we recovered a latency estimate by multiplying the mean of the leave-one-out latencies by *N* and subtracting (*N* − 1) times the latency of the curve that omitted that participant (34).

Within each listening environment, we tested the mean AV–AO latency difference by randomly swapping the full AO and AV curves within participants in 10,000 draws. We recomputed the jackknife and participant-level latencies on each draw. The two-sided test compared the absolute observed mean difference with the distribution of absolute permuted differences. We adjusted the two permutation *P* values using Holm’s procedure (35).

### Two-level moderated mediation

The mediation models used decoding scores for each speech chunk within each participant, story, and condition. Before extracting any means or single-lag scores, we standardized each feature across participants, conditions, stories, chunks, and lags. In the acoustic model, lip-contour decoding was the predictor and speech-envelope decoding was the mediator. We fit the model separately at each saved envelope lag. In the VBSR model, we used fixed summaries of articulatory-feature decoding as the predictor and of VBSR decoding as the mediator. Word-embedding decoding was the outcome in both models.

For lip contours and articulatory features, we located the peak of the condition-specific group decoding curve within 0–400 ms. For VBSR, we searched 0–600 ms. We averaged decoding scores in a 50-ms window centered on the relevant peak by interpolating at the window boundaries and integrating by the trapezoid rule. All observations within a condition shared that feature’s window. In both models, the word-embedding score was the arithmetic mean of the saved values from 400 to 600 ms.

We fit two-level structural equation models in R with lavaan (36), with speech chunks nested within participants and correlated participant-level random intercepts for the mediator and outcome. We regressed the mediator on the predictor (path a) and the outcome on both the mediator (path b) and the predictor (direct path c′). Modality (AO = −1, AV = +1) and listening environment (DS = −1, SS = +1) entered as observation-level main effects. We also included each factor’s interaction with the predictor on paths a and c′ and with the mediator on path b.

Corresponding slopes were constrained to be equal across the two levels. The product of the slopes for paths a and b gave the indirect effect in each condition. Each index of moderated mediation was half the difference in the indirect effect between the levels of one factor (AV − AO or SS − DS), averaged over the levels of the other factor.

We report regression slopes as *β* and the product of paths a and b as indirect *β*. We fit the original models by robust maximum likelihood and calculated 95% percentile confidence intervals from 2,000 bootstrap draws with maximum-likelihood refitting. We resampled participants, keeping all observations from each sampled participant together, and held the extraction windows and scaling parameters fixed. We used finite estimates from converged fits. We evaluated each estimate against zero using its confidence interval. In the speech-envelope model, the intervals were pointwise and unadjusted across mediator lags. The indirect effects describe statistical associations among the decoding measures.

### Phoneme-position analysis

We divided each story into intervals from one labeled phoneme onset to the next and assigned each articulatory event the position label of its interval. We excluded ambiguous or unassigned events. We trained and scored separate articulatory decoders for first phonemes and for positions two and later, with the same outer folds and chunk boundaries. We then refit the VBSR model with each articulatory predictor, using its own articulatory peak window and the same VBSR and word-embedding scores.

## Acknowledgments

This study was supported by the Science and Technology Innovation 2030-Brain Science and Brain-inspired AI Major Project (STI 2030—Major Project No. 2021ZD0201500).

## Notes

### Competing Interest Statement

The authors have declared no competing interest.

